# Indoleamine-2,3-dioxygenase (IDO1) restricts protective immunity and reprograms lung lipid metabolic pathways during *M. tuberculosis* infection

**DOI:** 10.64898/2026.12.09.772554

**Authors:** Annu Devi, Bindu Singh, Priyanka, Vinay Shivanna, Basil Antony, Caden W. Munson, Fanny Mercado-Marquez, Andres Martinez, Ruby Escobedo, Hadi Ul Bashar, Sadia Akter, Shabaana A. Khader, Deepak Kaushal, Smriti Mehra

## Abstract

The immunometabolic mechanisms enabling *Mycobacterium tuberculosis* (*Mtb*) to persist within granulomas remain incompletely understood. Indoleamine 2,3-dioxygenase 1 (IDO1, IDO), a tryptophan-catabolizing enzyme induced during *Mtb* infection has emerged as a potential regulator. IDO is highly induced in macrophages after *Mtb* infection, in mouse, nonhuman primate (NHP), and human lung granulomas. In NHPs, pharmacologic inhibition of IDO reduces bacterial burden and lung pathology while enhancing protective immune responses, including CD8⁺ T cell recruitment with improved lymphocyte–myeloid interactions. To mechanistically define the role of IDO in TB, we generated IDO⁻/⁻ mice on the C3HeB/FeJ background, which develop human-like necrotic lung granulomas. Following low dose aerosol challenge, IDO deficiency significantly reduced pulmonary *Mtb* burdens and enhanced cellular immune responses in the spleen during the chronic stage of infection. Notably, this coincided with enhanced expression of genes of cholesterol biosynthetic pathways in the lungs of wild-type vs in IDO⁻/⁻ mice. Our results suggest that the immune dysfunction associated with IDO induction during *Mtb* infection, impairs the ability of macrophages to potentially process cholesterol, a critical carbon source for *Mtb* persistence. Thus, IDO likely promotes a metabolic environment favorable for bacterial survival while suppressing protective immunity. Together, our novel results identify IDO as a key immunometabolic regulator of TB granuloma biology and potentially support therapeutic targeting of IDO as a host-directed strategy for TB control.

**Importance:** Tuberculosis kills more people than almost any other infection, in part because the bacteria hide inside walled-off pockets of inflamed tissue in the lung, where neither the immune system nor chemotherapy can kill them. This study points to one reason the immune system can stall. IDO, an enzyme that is switched on in infected lungs, appears to work in the bacteria’s favor by blunting the protective immune cells that would otherwise clear the infection, and also seems to leave infected cells unable to properly handle cholesterol, a fat the bacteria feed on to survive. When mice were engineered to lack this enzyme, they carried far fewer bacteria and mounted stronger immune responses. Because drugs that block IDO already exist and are being tested in cancer, the findings raise a practical possibility: treating the patient’s own biology alongside antibiotics, rather than relying on antibiotics alone, to shorten or strengthen tuberculosis treatment.

## Introduction

Tuberculosis (TB) remains the leading cause of death worldwide from a single infectious agent, responsible for approximately 1.25 million deaths annually. In the lung, infection with *Mycobacterium tuberculosis* (*Mtb*) triggers formation of granulomas—organized immune structures that represent the primary site of host–pathogen interaction. The cellular composition and cytokine milieu within granulomas critically shape infection outcome. Whereas some granulomas effectively control or eliminate *Mtb*, others support long-term bacterial persistence and eventual reactivation, underscoring the striking functional heterogeneity of these lesions.

Increasing evidence highlights the highly immunosuppressive nature of the TB granuloma microenvironment ((1, 2)). Granulomas from non-human primates (NHPs) exhibit high expression of the highly immunosuppressive enzyme indoleamine 2,3-dioxygenase 1 (IDO1, IDO) following infection ((3)). IDO catalyzes the rate-limiting step in tryptophan catabolism, converting tryptophan to kynurenine and downstream metabolites with potent immunosuppressive properties. These metabolites suppress CD4⁺ T cell proliferation, promote T cell apoptosis, and drive differentiation of regulatory T cells, thereby establishing an immunosuppressive microenvironment. IDO expression is also induced in *Mtb*-infected bone marrow–derived macrophages and in the lungs of infected mice (4). Consistent with these findings, metabolomic analyses of plasma from TB patients reveal marked activation of tryptophan catabolic pathways, including increased IDO activity, which declines following antimicrobial therapy (5, 6). In recent studies, systemic signatures to diagnose pulmonary TB and monitor treatment response found that IDO activity was one of two metabolic markers which showed excellent correlation with TB disease(7). IDO activity and its metabolic products were particularly sensitive biomarkers of pediatric TB(8) and during HIV/TB(9). These clinical observations align with data from animal models demonstrating that IDO induction within TB granulomas directly correlates with bacterial burden, whereas reduced IDO expression associates with improved immune responses and enhanced control of *Mtb* replication ((4, 10)). Together, these findings identify IDO as a key immunometabolic regulator of TB granuloma biology and support targeting this pathway as a host-directed therapeutic strategy, particularly in the context of drug-resistant TB and HIV co-infection. Important gaps remain in understanding the lung-specific role of IDO during TB pathogenesis and the development of the resulting immune response. Mechanistic evidence for IDO function in TB has been limited, in part because IDO⁻/⁻ knockout mice on the C57BL/6 background do not exhibit differences in *Mtb* burden or TB pathology ((11)). However, this strain of mice does not recapitulate key features of human TB lung pathology, particularly the formation of caseating and necrotizing granulomas. In human and NHP lesions, IDO expression is spatially localized to the myeloid cuff surrounding the hypoxic necrotic core of granulomas, suggesting a context-dependent role in disease progression ((1, 3, 4, 12)). It has also been hypothesized that IFN-responsive nitric oxide produced by lung macrophages in C57BL/6 mice is responsible for the resistance of this model to *Mtb* infection, but that such effects are not observed in either humans or NHPs. To address this limitation, we generated a systemic IDO knockout on the C3HeB/FeJ background, a murine model that develops human-like necrotic lung granulomas during *Mtb* infection ((13–16)). Using this system, we found that IDO is required for full *Mtb* virulence in the context of necrotizing granulomatous disease, in part by suppressing protective T cell responses. In the absence of IDO, pulmonary responses to infection were characterized by profound immunometabolic remodeling, including in cholesterol metabolism correlating with greater T cell immunity. Because cholesterol serves as an important carbon source supporting *Mtb* persistence, these findings suggest that IDO promotes a metabolic environment favorable for bacterial survival while simultaneously limiting protective immunity.

## Results

### IDO expression is induced in the wild-type mice after *Mtb* infection, but not in the Knockout mice

To mechanistically investigate the role of IDO during *Mtb* infection, an IDO knockout (IDO1⁻/⁻ or IDO⁻/⁻) on the C3HeB/FeJ mouse background was generated by Jackson Labs. Wild-type (WT) and IDO-deficient mice obtained by speed congenic transfer from C57Bl/6 IDO-/- KO were infected with a low-dose aerosol of the *Mtb* strain CDC1551 (25–50 colony-forming units), and animals were necropsied at specific time points post-infection to evaluate disease progression (**Fig 1a**)

**Figure 1.**
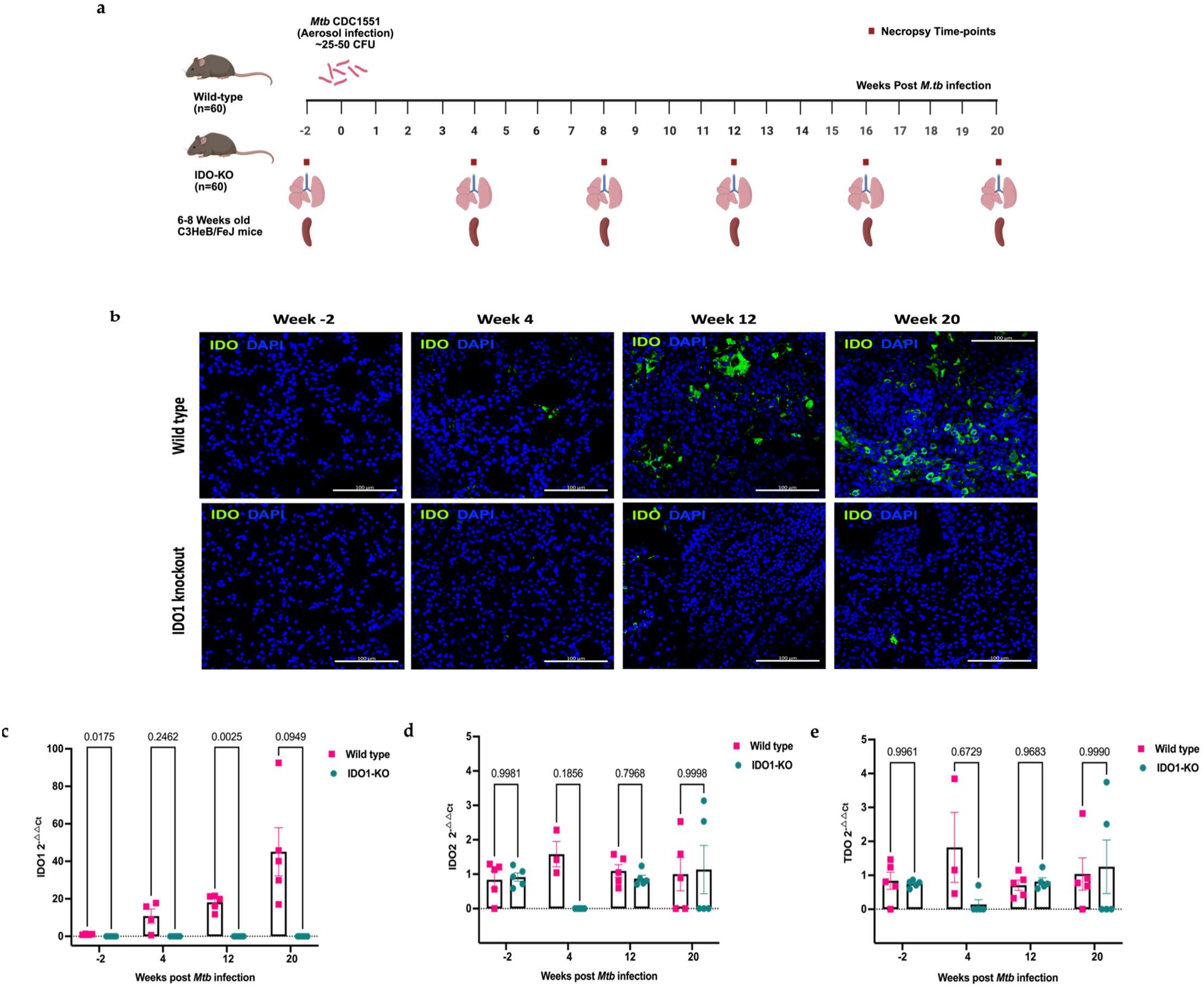
**IDO expression is induced in the wild-type mice after *Mtb* infection**. (a) Study outline (Created in BioRender. https://BioRender.com/fj54fvv). Wild-type and IDO1 KO C3Heb/FeJ mice were infected with a low dose of *Mtb* through the aerosol route. Randomly selected mice (n=5 per group) were euthanized at various time-points post infection. The experiment was repeated two times independently. (b) Confocal images of lung tissue stained with IDO1 (green) and nuclei (blue) captured at 10X at weeks −2, 4, 12, and 20 post infection. Images were captured using a Zeiss LSM 800 confocal microscope. Graphs showing the levels of (c) IDO1, (d) IDO2, and (e) TDO at weeks −2, 4, 12, and 20 post-infection (week −2 post-infection timepoint refers to the baseline/pre-infection time-point). Wild-type mice are shown in strawberry; IDO1 knockout mice in teal. Data are represented as mean ± SEM. P-values shown were obtained from mixed-effects analysis using Sidak’s multiple comparison test. P value is considered significant if p < 0.05.

IDO expression was quantified in the lungs and spleen of the WT and the IDO⁻/⁻ mice KO through qPCR and confocal microscopy. No IDO1 expression was detected in the lungs of either group prior to infection. Following *Mtb* infection, the expression of IDO1 protein was induced in the lungs of the WT mice at 4 weeks post infection and increased further at 12 and 20 weeks (**Fig 1b**). As expected, no IDO1 expression was detected in the lungs of IDO⁻/⁻ mice at any time point (**Fig 1b**). The expression of IDO1 mRNA was also undetected in the lungs of IDO⁻/⁻ mice at any time point, whereas statistically significant, progressively increasing levels of this transcript were detected in WT mice (**Fig 1c**). In contrast, basal IDO1 expression was detectable in the spleens of WT mice prior to infection and persisted throughout infection, whereas IDO1 expression was absent in the spleens of IDO⁻/⁻ animals (**Fig S1a**). To assess potential compensatory pathways, we also quantified the expression of the related tryptophan-catabolizing enzymes IDO2 and tryptophan 2,3-dioxygenase (TDO). Both the enzymes were expressed in the lungs before and after infection in WT and IDO⁻/⁻ KO mice (**Fig 1d, e**). TDO expression was also detectable in the spleen regardless of infection status in both groups (**Fig S1c**), whereas IDO2 expression was not detected in the spleen (**Fig S1b**).

### IDO knockout reduces lung bacterial burden but not pathology in Kramnik mouse model

Bacterial burdens in the lungs and spleens in the WT and IDO^-/-^ mice were quantified post-infection at multiple time points. At early stages of infection (weeks 4 and 8), pulmonary *Mtb* burdens were comparable between WT and IDO⁻/⁻ mice (**Fig 2a**). However, at later stages (weeks 12, 16, and 20), IDO-deficient mice exhibited significantly reduced bacterial burdens in the lungs compared with WT controls (**Fig 2a**). In contrast, no differences in bacterial burdens were observed in the spleens of WT and IDO⁻/⁻ mice at any time point examined (**Fig 2b**). Consistent with reduced pulmonary bacterial loads, the extent of lung pathology in IDO⁻/⁻ mice was lower at weeks 12, 16, and 20 post-infection, relative to WT mice (**Fig 2c-h**), although these differences did not reach statistical significance **(Fig 2i)**.

**Figure 2.**
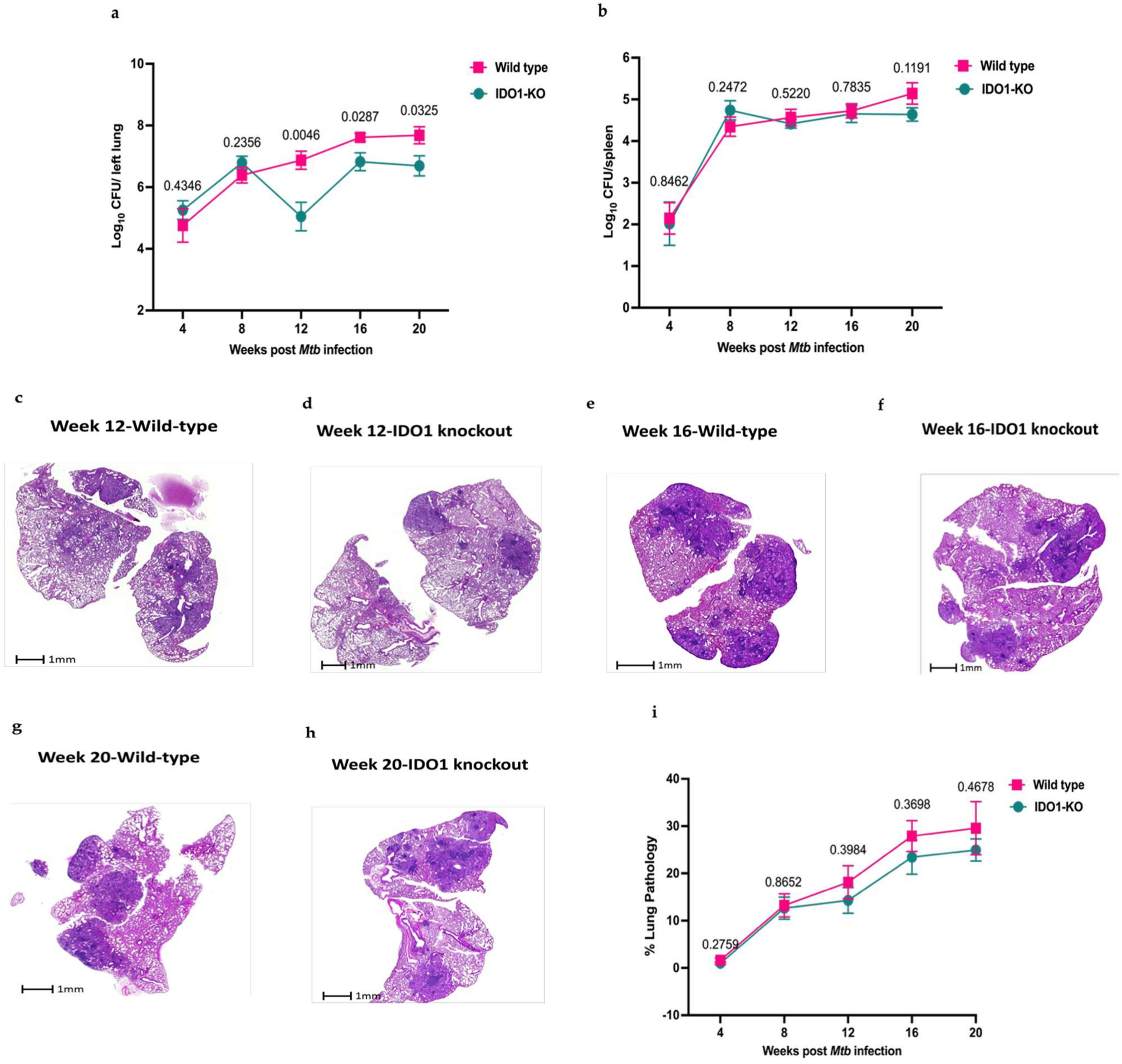
IDO1 deletion significantly reduces bacterial burden whereas pathology is not different. Graph showing *Mtb* burden at weeks 4, 8, 12, 16, and 20 post-infection in (a) lungs and (b) spleen (n=5/group). Wild-type mice are shown in strawberry; IDO1 knockout mice in teal. Data are represented as mean ± SEM. P-values shown were obtained from mixed-effects analysis using Tukey’s multiple comparison test. Representative images of H & E staining of lungs of (c) Wild-type, (d) IDO1 knockout at week 12, (e) Wild-type, (f)IDO1 knockout at week 16 and (g) Wild-type, (h) IDO1 knockout at week 20. (i) Graph showing the percentage lung pathology (area of lung occupied by granulomatous inflammation relative to total area scanned) calculated using one representative longitudinal section of the left lung lobe, n=5 mice/group/time-point, analyzed by a board-certified veterinary pathologist in the Wild type and knockout mice at various time points post-infection, quantified by HALO software. Wild-type mice are shown in strawberry; IDO1 knockout mice in teal. Data are represented as mean ± SEM. P-values shown were obtained from mixed-effects analysis using Tukey’s multiple comparison test. P value is considered significant if p < 0.05.

### IDO1 deficiency enhances adaptive immune responses during *Mtb* infection

IDO catalyzes the rate-limiting step in tryptophan catabolism, generating kynurenine and downstream metabolites that suppress T cell proliferation, promote apoptosis, and favor the differentiation of regulatory T cells. To determine how IDO deletion reshapes adaptive immunity during *Mtb* infection, we analyzed lymphocytic responses in single-cell suspensions from spleens by flow cytometry (Gating strategy is shown in **Fig S2**). At 8 weeks post-infection, the overall frequency and absolute counts of CD3⁺ T cells were significantly lower in IDO⁻/⁻ mice compared with WT controls (**Fig 3a, b**), whereas the relative proportions of CD4⁺ and CD8⁺ T cells were similar at this stage (**Fig 3c, d**). By week 16, however, IDO⁻/⁻ mice exhibited a significant expansion of CD8⁺ T cells (**Fig 3d**) accompanied by a relative reduction in CD4⁺ T cells (**Fig 3c**). Notably, we previously demonstrated in macaques that pharmacologic inhibition of IDO with D1MT increased granuloma-associated CD8⁺ T cells, which correlates with reduced bacterial burden ((10)), highlighting the functional relevance of this shift. Analysis of activation and memory phenotypes revealed qualitative differences in T cell responses between groups. Both CD4⁺ and CD8⁺ central (**Fig 3e, f**) and effector (**Fig 3g, h**) memory T cell subset frequencies were higher in IDO⁻/⁻, relative to WT mice, with several comparisons being significant. Both CD4⁺ and CD8⁺ T cell subsets exhibited increased central memory levels earlier in infection (week 8) (**Fig 3e-f**), a timepoint just prior to when differences in bacterial burdens between the two groups of mice became apparent. At later stages, when significantly lower *Mtb* burdens were detected in the lungs of IDO^-/-^ mice, spleens were characterized by significantly higher frequencies of effector memory CD4^+^ (**Fig 3g**) and CD8^+^ T cells (**Fig 3h**). Although total CD4⁺ T cell frequencies were lower in IDO⁻/⁻ mice, likely reflecting reduced bacillary burden, the proportion of activated CD4⁺ T cells were significantly higher in these mice at week 16 (**Fig 3i**), indicating enhanced functional activation in the absence of IDO In addition, IDO⁻/⁻ mice showed a significant early increase in B cell frequencies (**Fig 3j**). Interestingly, central memory responses were induced earlier during *Mtb* infection as compared to effector memory responses.

**Figure 3.**
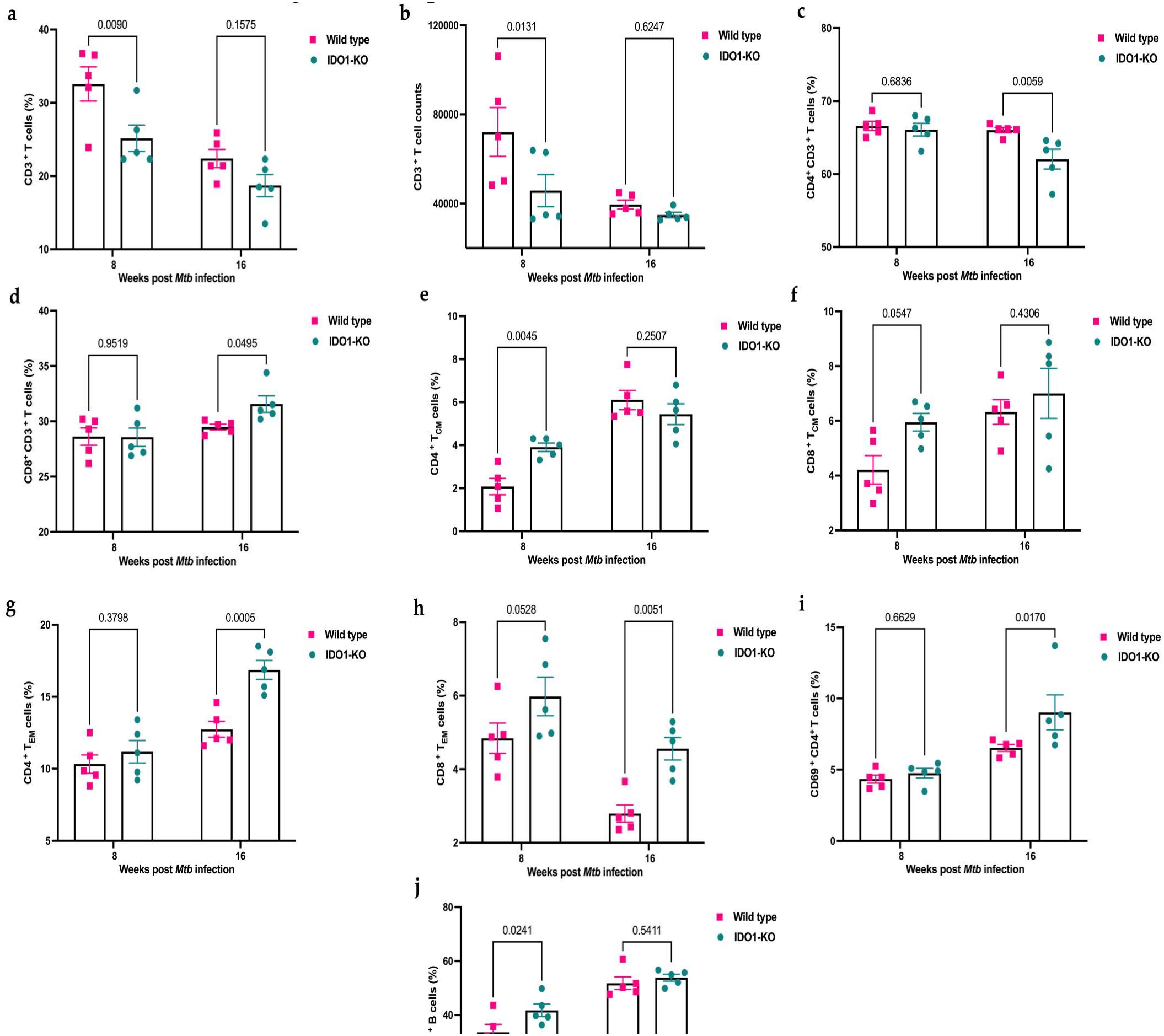
Immune responses in the spleen of Wild-type and IDO1 knockout mice at weeks 8 and 16 post-infection. Graph showing (a) CD3^+^ T cell frequencies, (b) CD3^+^ T cell counts, (c) CD4^+^ T cell frequencies, (d) CD8^+^ T cell frequencies, (e) CD4^+^ T central memory cell frequencies, (f) CD8^+^ T central memory cell frequencies, (g) CD4^+^ T effector memory cell frequencies, (h) CD8^+^ T effector memory cell frequencies, (i) CD69^+^ CD4^+^ T cell frequencies, (j) CD19^+^ B cell frequencies in the spleen of Wild-type and IDO1^-/-^ mice at different timepoints post-infection. Wild-type mice are shown in strawberry; IDO1 knockout mice in teal. Data are represented as mean ± SEM. P-values shown were obtained from 2-way ANOVA using uncorrected Fisher’s LSD test. P value is considered significant if p < 0.05.

Together, these findings suggest that IDO-mediated tryptophan depletion and kynurenine accumulation normally constrain T cell activation and memory differentiation during *Mtb* infection. In the absence of IDO, relief of this metabolic checkpoint enhances effector and memory T cell responses, as well as B cell expansion, thereby promoting improved immunological control of *Mtb*.

### IDO knockout mice exhibit altered myeloid cell responses in lungs

Since IDO expression primarily occurs on myeloid cells in the context of TB ((2, 10, 17)), we next examined whether IDO deletion influenced innate immune cell composition in the lung during *Mtb* infection (Gating strategy is shown in **Fig S3**). The frequency of alveolar macrophages (Siglec F⁺ CD11c⁺ cells) was significantly higher in the spleens of IDO⁻/⁻ mice compared with WT controls at both week 8 and week 20 post-infection (**Fig 4a**). In both groups of mice, AM frequency experienced a decline after week 8, suggesting that these cells experience destruction during the phase associated with higher *Mtb* replication and overall lung burdens. However, AM frequencies emerged significantly higher in the IDO-deficient mice at week 20, indicative of lower *Mtb* burdens in this group. In contrast, no significant differences were observed in the frequency of interstitial macrophages (Siglec F⁻ CD11c⁻ CD11b⁺ cells) between the two groups (**Fig 4b**). Neutrophil frequencies (Siglec F⁻ Ly6G⁺) were significantly lower in IDO⁻/⁻ mice at week 12 post-infection (**Fig 4c**). Lower numbers of neutrophils were also observed in the lung tissues of IDO knockout mice stained with neutrophil markers, Ly6G and myeloperoxidase (**Fig 4d**). As excessive neutrophil infiltration has been linked to heightened inflammation, tissue damage, and TB, the reduced neutrophil accumulation in IDO-deficient mice likely contributes to reduction in bacillary burdens and organ pathology observed in these animals. The frequency of classical dendritic cells (cDCs -Siglec F-CD11c+Ly6G- cells) was significantly higher in IDO knockout mice at week 12 post infection **(Fig 4e)**. In addition, the frequency of plasmacytoid dendritic cells (pDCs) was significantly increased in IDO⁻/⁻ mice (**Fig 4f**). We have previously identified pDCs as the major source of Type I IFN during *Mtb* infections ((17–19)), and it has been suggested that pDCs induce TB inflammation by recruiting IDO inflammatory macrophages and neutrophils ((20)). Collectively, these findings indicate that deletion of IDO significantly reshapes the pulmonary myeloid landscape during *Mtb* infection, recruiting macrophage and dendritic cell populations which promotes greater antigen presentation. This altered myeloid cell composition likely contributes to improved control of infection and reduced lung pathology in IDO-deficient mice

**Figure 4.**
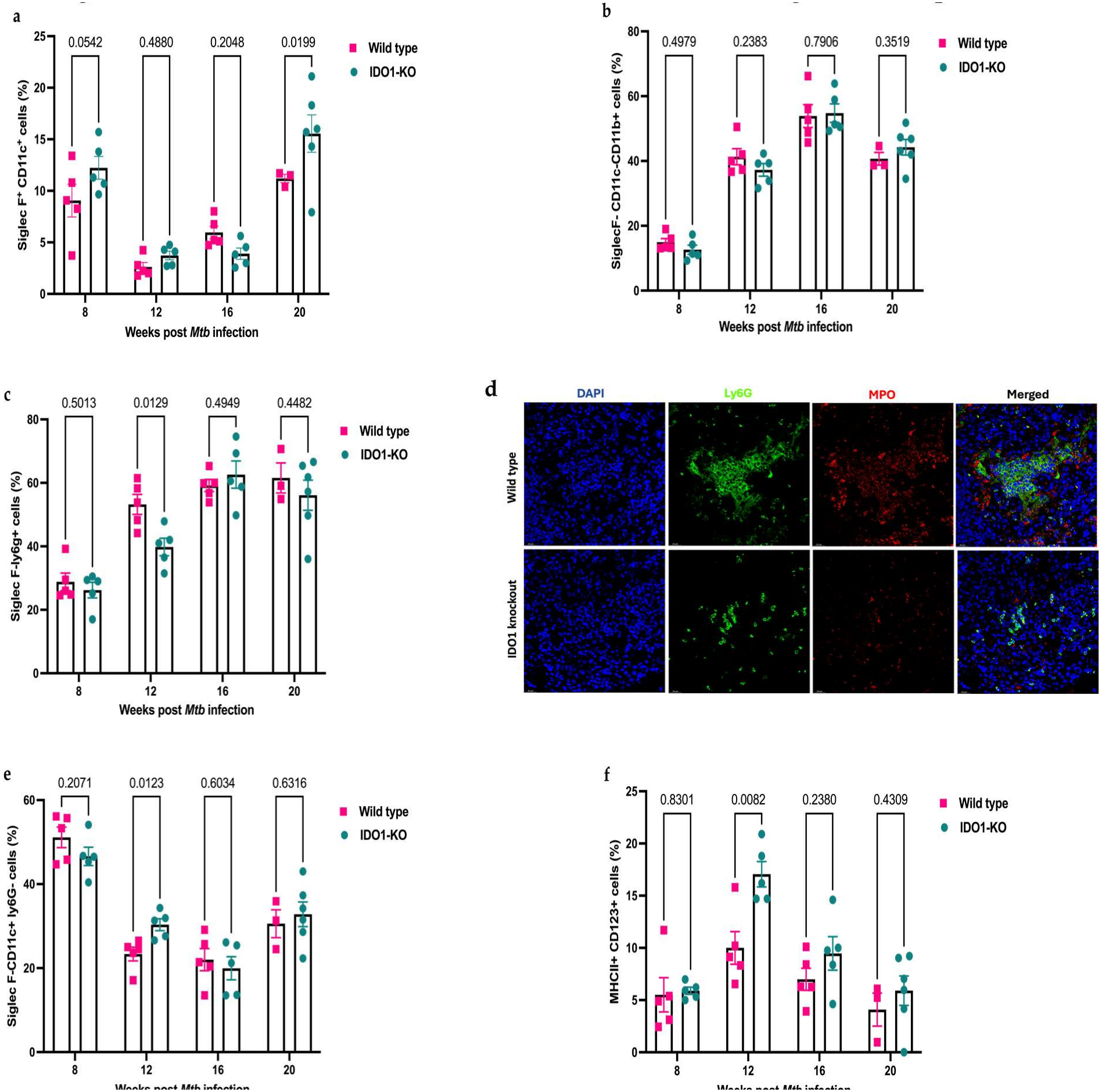
Immune responses in lungs of wild-type and IDO1 knockout mice at weeks 8, 12, 16, and 20 post-infection. Graph showing frequencies of (a) Siglec F^+^ CD11c^+^ alveolar macrophages, (b) Siglec F^-^ CD11c^-^ CD11b^+^ interstitial macrophages (although it is possible some monocytes are included in this gate), (c) Siglec F^-^ CD11c^+^ ly6G^-^ cells and (d) MHCII^+^ CD123^+^ plasmacytoid dendritic cells (e) Siglec F^-^ ly6g^+^ neutrophils, in the lungs of wild-type and IDO1^-/-^ mice at different timepoints post-infection. Wild-type mice are shown in strawberry; IDO1 knockout mice in teal. Data are represented as mean ± SEM. P-values shown were obtained from mixed-effects analysis using uncorrected Fisher’s LSD test. P value is considered significant if p < 0.05, (f) Representative confocal images of lung tissue stained with Neutrophil markers Ly6G (green), Myeloperoxidase (red) and DAPI (blue) in wild-type and IDO1 knockout mice captured at 40X at Week 12 post infection. Images were captured using Leica Stellaris 8 confocal microscope.

### IDO deficiency reshapes the early lung immunometabolism in response to *Mtb* infection

To define molecular mechanisms underlying the divergent *Mtb* infection phenotypes observed in IDO-deficient (IDO⁻/⁻) and WT mice, we performed whole-genome RNA sequencing (RNA-seq) on lung tissue collected from *Mtb*–infected animals at multiple time points. Principal Components Analysis (PCA) (**Fig 5a**) and sample-to-sample distance analysis (**Fig 5b**) indicated time as the major defining factor with small strain-specific differences at each time point between IDO-sufficient and -deficient hosts. Differential expression analysis across the three time points using Partek revealed 1595, and 429 differentially expressed genes (DEGs) at weeks 4 and 12 respectively, with p < 0.05. The top 20 DEGs expressed at Weeks 4 and 12 are summarized (**Tables 1 and 2**). Because bacterial burdens and lung pathology were comparable during early infection, we focused on the week 4 time point to capture transcriptional differences preceding the later divergence in disease outcome. At this stage, 144 genes were differentially expressed such that they were upregulated in WT mice (fold change > or equal to 2) and downregulated in IDO⁻/⁻ mice whereas 104 genes showed the opposite pattern. The top 20 upregulated and downregulated genes expressed at Weeks 4 are summarized (**Tables 3 and 4**). Ingenuity Pathway Analysis (IPA) identified 200 significantly enriched canonical pathways in the week 4 dataset (**Fig 5c**). Of these, 95 pathways were enriched for genes upregulated in WT and downregulated in IDO1⁻/⁻ mice, whereas 65 pathways showed the inverse pattern. These pathways broadly segregated into immune (**Fig 5d**) or metabolic (**Fig 5e**) functional categories. Two important results are worth noting. Expectedly, several pathways altered in the dataset directly reflected IDO enzymatic activity, including tryptophan degradation, aryl hydrocarbon receptor (AhR) signaling, xenobiotic metabolism, and NAD biosynthesis from tryptophan(21). The IDO–AhR axis is a well-characterized immunoregulatory pathway that integrates metabolic and immune signals to modulate inflammatory responses(22). Consistent with the genetic deletion of IDO, the expression of genes from these pathways were significantly reduced in IDO1⁻/⁻ mice, confirming functional inactivation of tryptophan catabolism in this model. Strikingly, majority of metabolic pathways enriched in WT lungs were related to **cholesterol biosynthesis**, with the top nine metabolic pathways belonging to this category (**Fig 5e**). Pathways involved in the transcriptional activation of cholesterol biosynthesis in response to low intracellular cholesterol were also significantly elevated in WT relative to IDO⁻/⁻ lungs. These findings indicate that despite comparable bacterial burdens and pathology at this early stage, **profound immunometabolic differences** exist between the two groups, implicating IDO as a regulator of host metabolic programs during TB infection.

**Figure 5.**
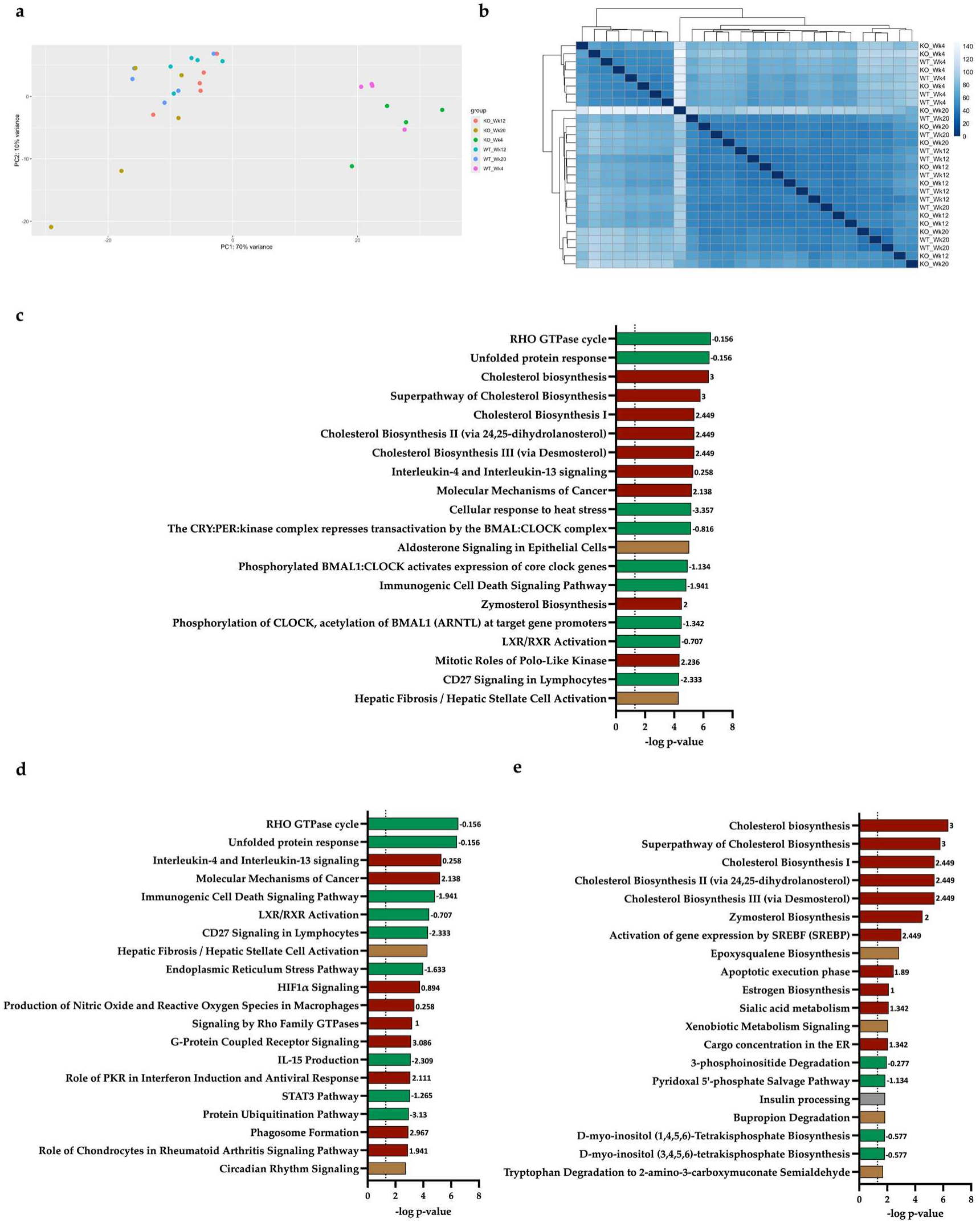
Transcriptional response of Wild-type and IDO1 knockout mice to *Mtb* infection at week 4. **(a)** Principal Component analysis plot, **(b)** Sample-to-sample distance analysis**, (c)** Pathways enriched in wild-type mice at week 4 post infection, **(d)** Immune pathways enriched in wild-type mice at week 4 post infection, **(e)** Metabolic pathways enriched in wild-type mice at week 4 post infection. The pathways were obtained through Ingenuity Pathway Analysis (IPA) using a cutoff of p < 0.05 and fold change of up: 1.2 and down: −1.2. X-axis represents −log p-value. The color of the bar represents the z score, red= positive z score, green=negative z score, grey= zero z score and brown= no activity pattern available. The z scores are mentioned in front of the bar.

**Table 1.** Differentially expressed genes in the Wild-type mice at Week 4.

| **Gene name** | **Ratio** | **Log2 Ratio** | **Fold change** | **P value** | **FDR step up** |
|---|---|---|---|---|---|
| B430010I23Rik | 6.96E-02 | -3.84E+00 | -1.44E+01 | 1.56E-27 | 3.56E-23 |
| Gpr146 | 6.71E-01 | -5.75E-01 | -1.49E+00 | 4.50E-12 | 5.13E-08 |
| Ido1 | 5.86E+01 | 5.87E+00 | 5.86E+01 | 3.30E-08 | 2.51E-04 |
| Mtmr7 | 3.31E-01 | -1.60E+00 | -3.02E+00 | 1.25E-07 | 7.11E-04 |
| 6430573F11Rik | 4.83E+00 | 2.27E+00 | 4.83E+00 | 2.87E-07 | 1.31E-03 |
| Alas1 | 6.20E-01 | -6.90E-01 | -1.61E+00 | 4.16E-07 | 1.58E-03 |
| Hgsnat | 7.02E-01 | -5.10E-01 | -1.42E+00 | 5.62E-07 | 1.83E-03 |
| Jade2 | 7.19E-01 | -4.77E-01 | -1.39E+00 | 1.10E-06 | 3.14E-03 |
| AI429214 | 2.27E+00 | 1.18E+00 | 2.27E+00 | 2.32E-06 | 5.32E-03 |
| Mtmr4 | 6.85E-01 | -5.47E-01 | -1.46E+00 | 2.37E-06 | 5.32E-03 |
| Stip1 | 5.35E-01 | -9.02E-01 | -1.87E+00 | 2.56E-06 | 5.32E-03 |
| Mlec | 7.76E-01 | -3.67E-01 | -1.29E+00 | 2.87E-06 | 5.45E-03 |
| ENSMUSG00000018334.16 | 7.12E-01 | -4.90E-01 | -1.40E+00 | 3.24E-06 | 5.69E-03 |
| Herpud1 | 6.11E-01 | -7.10E-01 | -1.64E+00 | 3.91E-06 | 6.37E-03 |
| Zdhhc2 | 2.33E+00 | 1.22E+00 | 2.33E+00 | 4.34E-06 | 6.60E-03 |
| Cables1 | 5.83E-01 | -7.79E-01 | -1.72E+00 | 5.46E-06 | 7.78E-03 |
| Klf9 | 6.24E-01 | -6.79E-01 | -1.60E+00 | 7.60E-06 | 1.01E-02 |
| Epha4 | 1.46E+00 | 5.41E-01 | 1.46E+00 | 7.97E-06 | 1.01E-02 |
| Shroom3 | 7.83E-01 | -3.53E-01 | -1.28E+00 | 9.56E-06 | 1.15E-02 |
| D8Ertd82e | 1.50E+00 | 5.87E-01 | 1.50E+00 | 1.58E-05 | 1.81E-02 |

**Table 2.** Differentially expressed genes in the Wild-type mice at Week 12.

| **Gene name** | **Ratio** | **Log2 Ratio** | **Fold change** | **P value** | **FDR step up** |
|---|---|---|---|---|---|
| B430010I23Rik | 7.96E-02 | -3.65E+00 | -1.26E+01 | 4.04E-30 | 9.22E-26 |
| Mtmr7 | 2.48E-01 | -2.01E+00 | -4.03E+00 | 1.52E-16 | 1.73E-12 |
| Ido1 | 1.37E+02 | 7.10E+00 | 1.37E+02 | 3.77E-15 | 2.87E-11 |
| D8Ertd82e | 1.67E+00 | 7.37E-01 | 1.67E+00 | 5.07E-11 | 2.89E-07 |
| ENSMUSG00000098050.1 | 1.85E-02 | -5.75E+00 | -5.39E+01 | 5.36E-09 | 2.45E-05 |
| Hgsnat | 7.13E-01 | -4.88E-01 | -1.40E+00 | 5.10E-08 | 1.94E-04 |
| Hspa1b | 1.16E-01 | -3.10E+00 | -8.59E+00 | 1.74E-06 | 5.66E-03 |
| Pdgfrl | 2.41E+00 | 1.27E+00 | 2.41E+00 | 3.28E-06 | 9.36E-03 |
| Gm16192 | 4.87E-02 | -4.36E+00 | -2.05E+01 | 1.45E-05 | 3.67E-02 |
| Hspa1a | 1.17E-01 | -3.09E+00 | -8.53E+00 | 2.77E-05 | 6.21E-02 |
| Cyr61 | 4.68E-01 | -1.10E+00 | -2.14E+00 | 2.99E-05 | 6.21E-02 |
| Gm20481 | 3.44E-02 | -4.86E+00 | -2.91E+01 | 5.80E-05 | 1.10E-01 |
| Hspa1l | 1.82E-01 | -2.46E+00 | -5.49E+00 | 1.54E-04 | 2.71E-01 |
| Nol12 | 5.78E-01 | -7.91E-01 | -1.73E+00 | 2.43E-04 | 3.96E-01 |
| Nr4a1 | 4.02E-01 | -1.31E+00 | -2.49E+00 | 3.17E-04 | 4.83E-01 |
| Il6 | 3.04E-01 | -1.72E+00 | -3.29E+00 | 5.66E-04 | 8.07E-01 |
| ENSMUSG00000015852.13 | 2.83E+00 | 1.50E+00 | 2.83E+00 | 6.34E-04 | 8.30E-01 |
| Ighv14-4 | 7.92E+00 | 2.99E+00 | 7.92E+00 | 6.55E-04 | 8.30E-01 |
| Gm14207 | 2.38E+00 | 1.25E+00 | 2.38E+00 | 9.93E-04 | 1.00E+00 |
| Dusp14 | 7.67E-01 | -3.83E-01 | -1.30E+00 | 9.99E-04 | 1.00E+00 |

Top 20 Differentially expressed genes (DEGs) in the wild-type mice compared with the IDO1 knockout mice at week 12 based on p-values. obtained from Partek Flow analysis. Ratio is derived from the direct division of the mean expression values of the wild-type and IDO1 knockout groups. When ratio is greater than 1 the fold change is identical to ratio. When ration is less than 1 the fold change is calculated as -1/ratio.

**Table 3.**
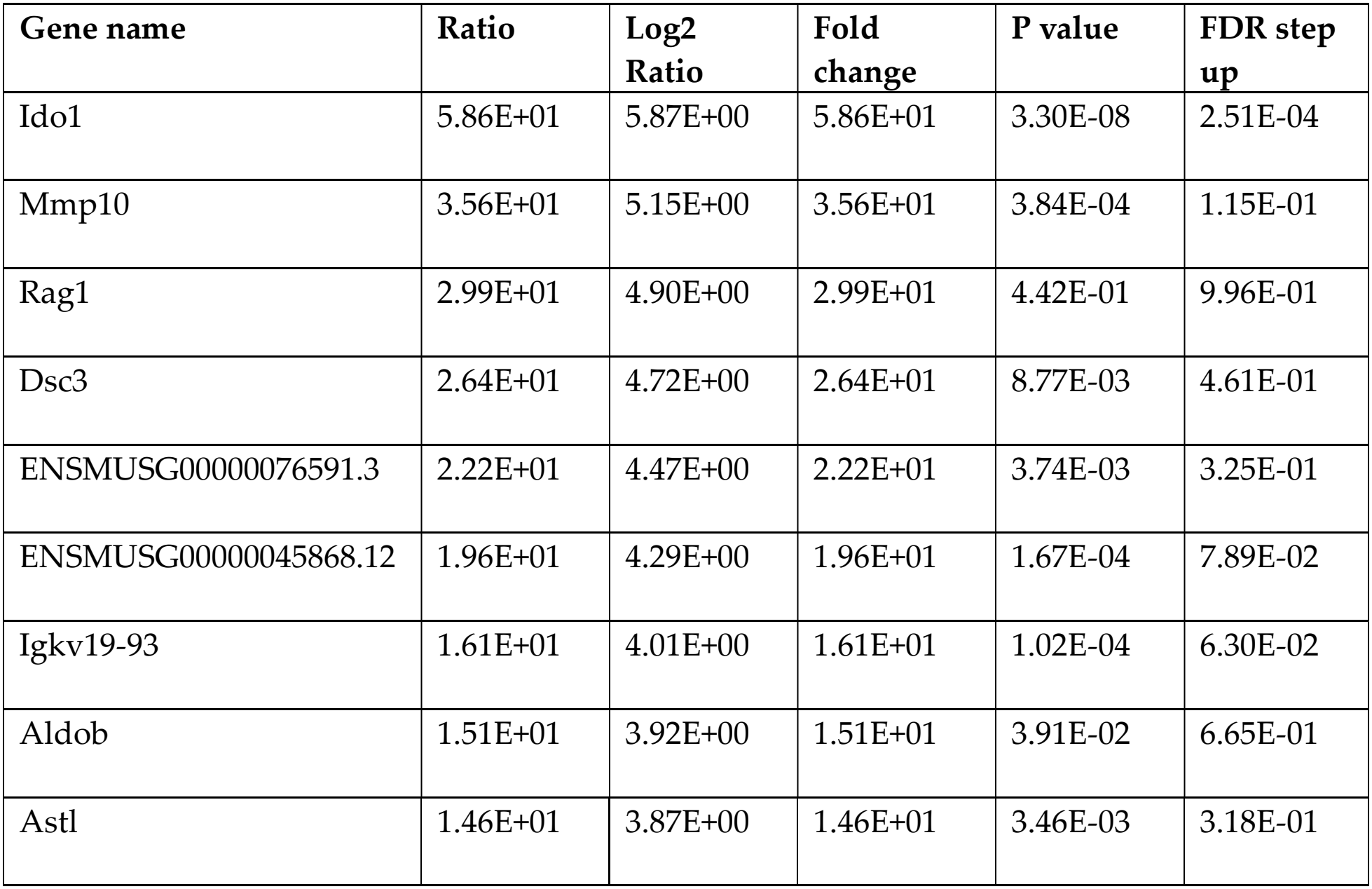
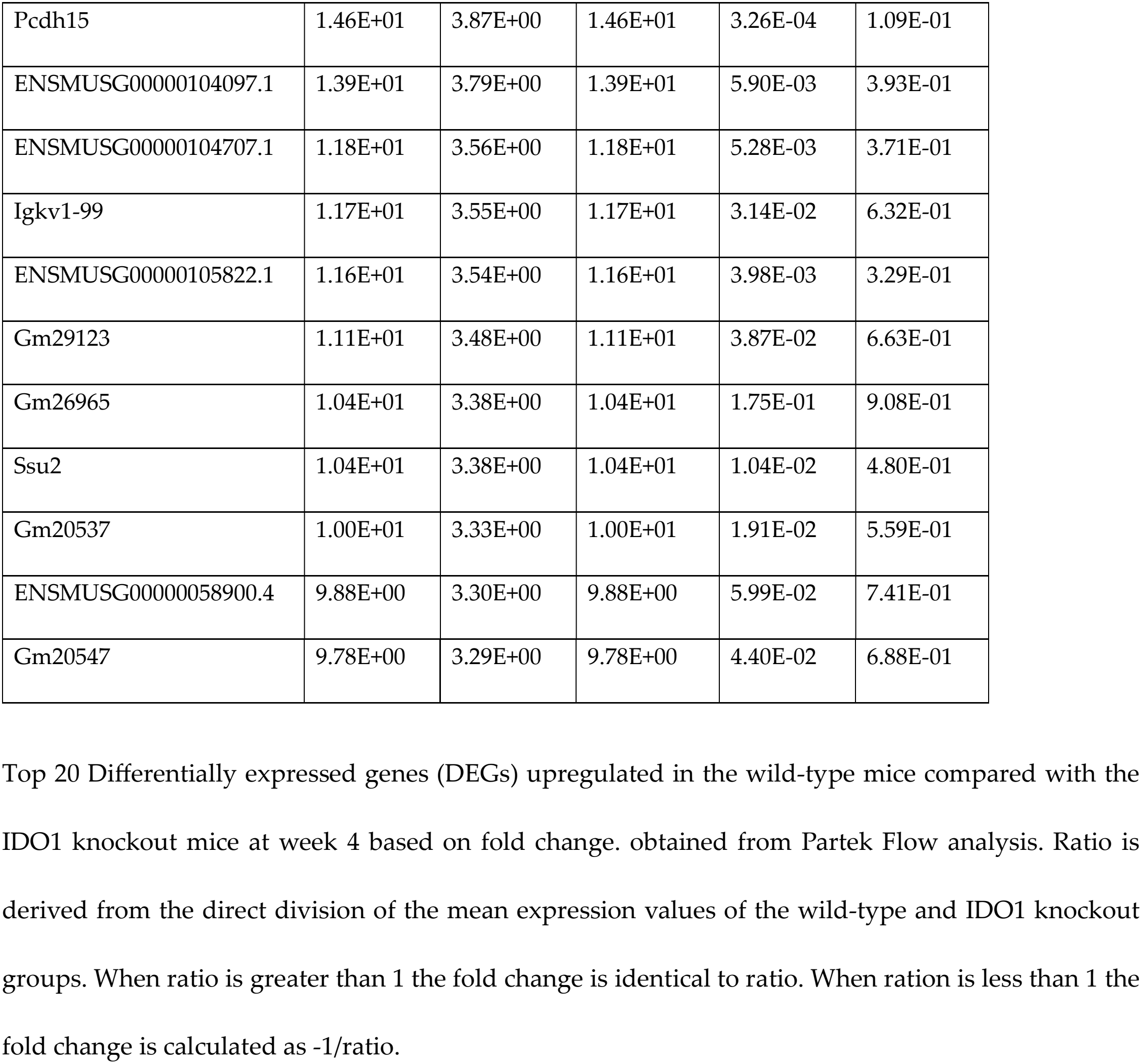
Top upregulated genes in wild-type, relative to IDO^-/-^ KO mice, at week 4.

**Table 4.** Top downregulated genes in wild-type, relative to IDO^-/-^ mice, at week 4.

| **Gene name** | **Ratio** | **Log2 Ratio** | **Fold change** | **P value** | **FDR step up** |
|---|---|---|---|---|---|
| ENSMUSG00000104882.1 | 8.78E-03 | -6.83E+00 | -1.14E+02 | 1.84E-02 | 5.54E-01 |
| Snord21 | 2.25E-02 | -5.48E+00 | -4.45E+01 | 2.83E-01 | 9.62E-01 |
| Snora81 | 2.28E-02 | -5.45E+00 | -4.38E+01 | 3.92E-01 | 9.93E-01 |
| ENSMUSG00000098050.1 | 4.81E-02 | -4.38E+00 | -2.08E+01 | 1.22E-04 | 6.79E-02 |
| 4930403P22Rik | 6.08E-02 | -4.04E+00 | -1.65E+01 | 2.08E-02 | 5.69E-01 |
| Trpc2 | 6.22E-02 | -4.01E+00 | -1.61E+01 | 9.29E-03 | 4.61E-01 |
| Camp | 6.41E-02 | -3.96E+00 | -1.56E+01 | 8.42E-03 | 4.61E-01 |
| B430010I23Rik | 6.96E-02 | -3.84E+00 | -1.44E+01 | 1.56E-27 | 3.56E-23 |
| ENSMUSG00000100318.2 | 7.09E-02 | -3.82E+00 | -1.41E+01 | 3.14E-02 | 6.32E-01 |
| ENSMUSG00000081160.1 | 9.13E-02 | -3.45E+00 | -1.10E+01 | 1.06E-02 | 4.81E-01 |
| Gcom1 | 9.11E-02 | -3.46E+00 | -1.10E+01 | 9.82E-02 | 8.17E-01 |
| Plxna4os2 | 9.35E-02 | -3.42E+00 | -1.07E+01 | 2.76E-01 | 9.61E-01 |
| Gm20503 | 9.47E-02 | -3.40E+00 | -1.06E+01 | 1.12E-01 | 8.42E-01 |
| ENSMUSG00000102914.1 | 9.55E-02 | -3.39E+00 | -1.05E+01 | 2.05E-02 | 5.69E-01 |
| Gm25939 | 9.90E-02 | -3.34E+00 | -1.01E+01 | 1.06E-01 | 8.30E-01 |
| n-R5s64 | 9.89E-02 | -3.34E+00 | -1.01E+01 | 3.69E-02 | 6.52E-01 |
| ENSMUSG00000107869.1 | 1.01E-01 | -3.31E+00 | -9.91E+00 | 1.67E-02 | 5.36E-01 |
| Snora36b | 1.01E-01 | -3.31E+00 | -9.89E+00 | 2.91E-01 | 9.66E-01 |
| ENSMUSG00000099019.1 | 1.02E-01 | -3.29E+00 | -9.77E+00 | 1.69E-02 | 5.36E-01 |
| ENSMUSG00000051037.15 | 1.04E-01 | -3.26E+00 | -9.60E+00 | 5.02E-02 | 7.15E-01 |

Top 20 Differentially expressed genes (DEGs) downregulated in the wild-type mice compared with the IDO1 knockout mice at week 4 on the basis of fold change. obtained from Partek Flow analysis. Ratio is derived from the direct division of the mean expression values of the wild-type and IDO1 knockout groups. When ratio is greater than 1 the fold change is identical to ratio. When ration is less than 1 the fold change is calculated as -1/ratio.

*Mtb* is known to utilize host-derived cholesterol as a major carbon and energy source, supporting bacterial growth, persistence, and synthesis of virulence-associated cell envelope lipids. Our results suggest that IDO activity may indirectly promote host lipid metabolic programs that favor bacterial persistence. This potentially impairs cholesterol uptake, resulting in the induction of cholesterol biosynthesis (**Fig 5e**). By promoting the formation of lipid-laden “foamy” macrophages, *Mtb* accesses cholesterol, helping it synthesize virulence-associated cell envelope lipids and sustain chronic infection ((23)). Our results identify that this process is impaired in IDO-deficient mice, which therefore control *Mtb* infection better. The link between IDO, inflammation, and cholesterol metabolism via regulation of macrophage cholesterol uptake is established in cardiovascular disease ((24)), although this is the first indication, to the best of our knowledge, of this link in TB pathogenesis.

Other metabolic changes included i) the sialic acid metabolism pathway, which can also be salvaged as a carbon sources ((25)) – this pathway was also significantly induced in WT/repressed in KO mice; ii) pathways related to increased glucose uptake/utilization, e.g., 3-phosphoinositide degradation pathway, which regulates insulin signaling, glucose uptake, and mitochondrial function by degrading lipids to increase glucose availability as a carbon source; iii) insulin processing; iv) d-myo-inositol 1,4,5,6-tetrakisphosphate [Ins(1,4,5,6)P4], which is induced in response to infection, regulating Chloride (Cl^-^) levels; v) D-myo-inositol-5-phosphate (PI5P), involved in insulin signaling, intersecting with the PI3K/Akt pathway and which also leads to the induction of the major cellular metabolic sensor AMPK (**Fig 5e**). Together, these results delineate a major shift in the metabolic state of the lungs of WT mice post-*Mtb* infection, relative to IDO-deficient mice, with the former being characterized by significantly higher cholesterol and other alternative carbon source utilization.

While a large majority of pathways which were significantly perturbed in WT vs KO mice after *Mtb* infection were metabolic in nature, key differences in immunological processes were related to ‘IL-4/IL-13 signaling’, signifying that Th2 responses are induced at lower levels in IDO-deficient mice; ‘Cell Death Signaling’, ‘CD27 Signaling in Lymphocytes’,‘IL-15 signaling’ and ‘Production of Nitric Oxide and Reactive Oxygen Species in Macrophages’ indicating strong Th1 responses in WT relative to IDO-deficient mice; as well as HIF1α signaling, suggesting activation of VEGF/GLUT1 in necrotic granulomas being formed at this time in WT mice.

#### Temporal evolution of transcriptional responses to *Mtb* infection in WT and IDO-deficient mice

We next examined how lung transcriptional responses to *Mtb* infection evolved over time in WT and IDO1-deficient mice by performing transcriptomic analyses at week 12 post-infection, when differences in bacterial burden and lung pathology between the two groups are evident. Interestingly, the strong enrichment of metabolic pathways observed at week 4—particularly those related to cholesterol biosynthesis in WT mice—was no longer prominent by week 12 (**Fig 6a**). Instead, these early metabolic signatures were replaced by pathways associated with metabolic stress adaptation and energy homeostasis These included pathways involved in detoxification of byproducts generated during glycolysis and lipid metabolism (e.g., ‘Methylglyoxal Degradation VI’ and ‘SUMOylation of DNA Methylation Proteins’), mobilization of alternative carbon sources to meet energy demands (e.g., ‘D-Mannose Degradation and Glycerol Degradation’), and maintenance of essential metabolic cofactors such as folate through folate polyglutamylation pathways (**Fig 6c**). In contrast, pathways directly linked to IDO activity remained consistently different between WT and IDO-deficient mice across time points. This included ‘Xenobiotic Metabolism’ and ‘Aryl Hydrocarbon Receptor’ (AhR) signaling, tryptophan degradation pathways, and NAD biosynthesis from tryptophan, reflecting the persistent metabolic consequences of IDO deletion. In parallel, several immune-related pathways showed differential regulation between the two groups at week 12 (**Fig 6b**). These pathways were primarily associated with mitigation of inflammatory stress and host responses to infection, including the unfolded protein response and signaling pathways involved in innate immune activation, such as Toll-like receptor (TLR) and NOD1/2 signaling, as well as pathways linked to immunogenic cell death and Th1 responses.

**Figure 6.**
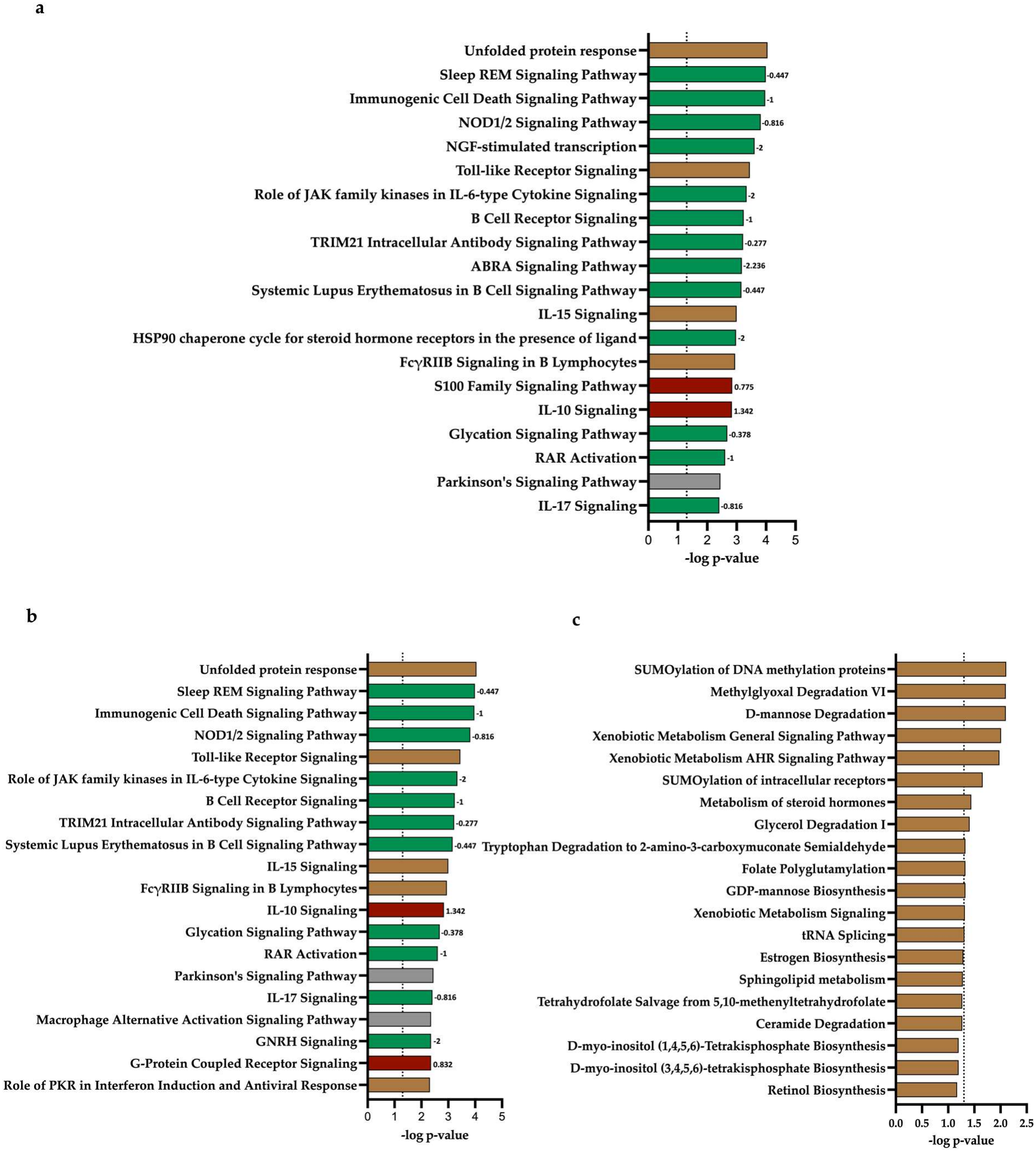
Transcriptional response of wild-type and IDO1 knock-out mice to *Mtb* infection at week 12. **(a)** Pathways enriched in wild-type mice at week 12 post infection, **(b)** Immune pathways enriched in wild-type mice at week 12 post infection, **(c)** Metabolic pathways enriched in wild-type mice at week 12 post infection. The pathways were obtained through Ingenuity Pathway Analysis (IPA) using a cutoff of p < 0.05 and fold change of up: 1.2 and down: −1.2. X-axis represents −log p-value. The color of the bar represents the z score, red= positive z score, green=negative z score, grey= zero z score and brown= no activity pattern available. The z scores are mentioned in front of the bar.

Collectively, these analyses reveal a **dynamic temporal shift in host transcriptional programs during *Mtb* infection**, strongly influenced by IDO activity. Early differences between WT and IDO-deficient mice are dominated by metabolic pathways, particularly cholesterol biosynthesis, whereas later stages of infection increasingly involve pathways associated with metabolic stress adaptation, immune signaling, and regulation of protein translation.

## Discussion

Tryptophan metabolism through the rate-limiting enzyme IDO1 represents a central immunometabolic checkpoint that shapes host responses to infection ((26)). In this study, we demonstrate that the absence of IDO reshapes host immunity and pulmonary metabolism during *Mtb* infection, resulting in improved bacterial control during chronic TB. In the C3HeB/FeJ mouse model, which recapitulates features of human TB pathology important for the pathogenesis of TB ((13, 14)) but not observed in C57/BL6 mice, IDO deficiency improved control of pulmonary *Mtb* burden during chronic infection and was associated with enhanced T cell activation and memory differentiation, remodeling of pulmonary myeloid populations, and profound transcriptional changes in metabolic pathways within the infected lung, but not total pathology. Notably, we identify a previously unrecognized link between IDO activity and host cholesterol metabolism – IDO-sufficient mice exhibited strong induction of genes which encode proteins involved in cholesterol biosynthesis, relative to IDO-deficient mice. These results suggest that IDO is required to engineer a host response that can potentially generate metabolic substrates favorable for *Mtb* persistence. Based on these results we hypothesize that the induction of IDO by *Mtb* infection may result in dysregulation of cholesterol metabolism. These findings position IDO as a key regulator at the intersection of immune regulation and host metabolic adaptation during TB.

Our findings indicate that IDO is strongly induced in the lungs of C3HeB/FeJ mice during progressive *Mtb* infection, consistent with previous observations in human ((2)), NHP ((3, 4, 17, 27)) , and murine ((4, 11)) TB lesions as well as in in vitro macrophage cultures ((11)). Importantly, deletion of IDO did not affect early *Mtb* growth in this low-dose infection model but resulted in significantly reduced pulmonary bacterial burdens during later stages of infection. This delayed divergence suggests that IDO does not primarily influence early innate containment of *Mtb* but instead modulates host immune responses over time that specifically shape the trajectory of chronic infection. These results are consistent with the fact that while IDO is mostly expressed on inflammatory myeloid subpopulations such as interstitial macrophages ((17)) or lineage-negative non-hematopoietic cells such as myeloid-derived suppressor cells (MDSCs) ((28)), which are heavily recruited to the lung compartment after infection, its primary known immunoregulatory effects are mediated through suppression of adaptive immune functions. These include the suppression of effector functions and the enhancement of the Treg component(29). Specifically, with respect to TB, we have recently shown that the blockade of IDO activity results in a significant increase in both the frequency of cytolytic T cells in the granuloma core and their interaction with infected myeloid cells(30). We used a low-dose C3HeB/FeJ infection model, where the first four to eight weeks constitute the early stages of infection with respect to bacillary replication and pathological lesions appeared at the week four timepoint. Since *Mtb* burdens in the acute stage were unperturbed as a function of IDO expression, it is unsurprising that we do not find significant differences in lung pathology between the two groups. We surmise that comparable *Mtb* replication at acute stages generates comparable initial pathology in both groups, which is not resolved over time, but the trajectory of bacterial replication is slowed in the IDO^-/-^ group due to the relief in immunoregulation, leading to measurable reduction in *Mtb* burdens during the chronic stages of infection.

The modulation of genes expressing proteins involved in cholesterol biosynthesis in an IDO-dependent manner should also be analyzed in the same context. The cholesterol biosynthesis expression signature was primarily observed during acute infection (week 4) and normalized during chronic infection (week 12). At the earlier timepoint there were no *Mtb* burden differences between the two strains, but emerged later. Our results therefore suggest that *Mtb* infection probably induce cholesterol biosynthesis in an IDO-dependent manner, leading to optimal pathogenesis. In the absence of such a response, adaptive immune responses are likely not compromised and therefore bacterial replication is reduced during chronic infection.

IDO deletion had a major impact on adaptive immune responses. Although overall CD4⁺ T cell frequencies were reduced in IDO-deficient mice (likely a result of reduced *Mtb* antigenic burdens in this group), the proportion of activated CD4⁺ T cells and both central and effector memory T cell populations were significantly increased in spleen. Moreover, IDO-deficient mice displayed an expansion of CD8⁺ T cells during later stages of infection. These findings are consistent with the known immunosuppressive functions of IDO-mediated tryptophan catabolism, which limit T cell proliferation and promote regulatory T cell differentiation through depletion of tryptophan and accumulation of kynurenine metabolites. In the absence of IDO activity, relief of this metabolic checkpoint likely enhances T cell activation and memory differentiation, thereby improving host control of infection. Notably, these results align with our previous work in NHPs, demonstrating that pharmacologic inhibition of IDO with D-1-MT increased granuloma-associated CD8⁺ T cell responses ((10)) and reduced bacterial burden ((4)), suggesting that IDO regulates conserved immune mechanisms across species. Interestingly, effector memory responses persisted longer than central memory ones in the spleens of IDO^-/-^ KO mice. In a mouse model of TB, we expected effector/effector memory responses to dominate earlier, and therefore our finding is counterintuitive. Two potential explanations exist. The first could be that kynurenine pathway metabolites, released due to IDO induction and enzymatic activity, are selectively toxic to actively proliferating effector cells. Thus, effector responses may be rescued in the setting of low IDO expression. Alternatively, the loss of IDO in the KO likely leads to high levels of mTORC1 via amino acid sensing of elevated tryptophan levels, leading to increased effector memory T cell frequencies.

In addition to effects on adaptive immunity, IDO deletion substantially reshaped the pulmonary innate immune landscape. IDO-deficient mice exhibited increased frequencies of alveolar macrophages and plasmacytoid dendritic cells, along with reduced neutrophil accumulation during infection. Excessive neutrophilic inflammation has been strongly associated with severe TB pathology and tissue damage in both human disease and animal models, and particularly in the C3HeB/FeJ mouse model. The reduced neutrophil recruitment observed in IDO-deficient mice may therefore contribute to the improved bacterial control observed in these animals. Increased macrophage and dendritic cell populations suggest enhanced antigen presentation and T cell priming, thereby supporting the more robust adaptive responses observed in the absence of IDO.

A particularly striking finding of this study was the profound immunometabolic remodeling revealed by transcriptomic analysis of infected lungs. Even at an early time-point when bacterial burdens and pathology were similar between wild-type and IDO-deficient mice, extensive differences in gene expression were evident. Among these, pathways associated with cholesterol biosynthesis were strongly enriched in the lungs of WT mice relative to IDO-deficient animals. Cholesterol and lipid metabolism plays a critical role in TB pathogenesis (31), as *Mtb* utilizes host-derived cholesterol as an important carbon and energy source (32) and lipids like triglycerides promote the formation of lipid-rich, foamy macrophages to sustain intracellular survival (33)(34). It must be clarified here, however, that the tie-in between TB pathogenesis, lipid metabolism and foamy macrophages has been directly demonstrated for triglycerides and not cholesterol(34). It has been shown that dysregulation of host lipid metabolism generates a less stressful intracellular environment for *Mtb*, potentially promoting greater virulence (35). The enhanced expression of cholesterol biosynthetic pathways in WT mice therefore suggests that IDO activity may promote metabolic conditions that favor bacterial persistence and pathogenicity. As such, our findings and their interpretation are quite novel, as the link between host cholesterol metabolism and IDO/tryptophan metabolism has not been studied earlier, to the best of our knowledge, in TB or elsewhere.

These observations reveal a previously underappreciated connection between IDO activity and host lipid metabolism during TB infection. While IDO is classically viewed as an immunoregulatory enzyme, emerging evidence suggests that metabolic pathways regulating immune cell function are tightly linked to host defense. Our data indicate that IDO-driven metabolic programs may influence macrophage lipid handling and cholesterol availability in infected tissues, potentially providing *Mtb* with access to host-derived nutrients required for long-term persistence. Additional metabolic pathways identified in our transcriptomic analysis further support the concept that IDO influences host metabolic reprogramming during TB. Pathways related to sialic acid metabolism, glucose uptake and utilization, phosphoinositide signaling, and AMPK activation were differentially regulated between the two groups. These pathways are known to regulate cellular energy balance and metabolic adaptation during infection, suggesting that IDO activity broadly shapes the metabolic landscape of the infected lung.

Together, these findings identify IDO as a key immunometabolic regulator during *Mtb* infection. By linking tryptophan catabolism with host lipid and energy metabolism, IDO may create a tissue environment that both suppresses protective immune responses and supports bacterial persistence. Conversely, disruption of IDO activity enhances adaptive immune activation, alters innate immune composition, and limits metabolic pathways that may benefit the pathogen.

In conclusion, our study highlights IDO as an important host factor influencing the outcome of TB infection through coordinated regulation of immune and metabolic pathways. These findings support the growing concept that targeting host immunometabolic checkpoints may potentially represent a promising strategy for host-directed therapy against TB.

## Limitations and Future Directions

Some potential limitations of this study should be considered. First, our experiments employed a global genetic deletion of IDO, which does not allow discrimination between the relative contributions of specific cellular sources of IDO within the lung. IDO is primarily expressed by myeloid cell populations during infection, as well as potentially by non-hematopoietic cells ((36)). Future studies using conditional or cell type–specific deletion approaches will help determine which cellular compartments are primarily responsible for the immunometabolic effects observed here. Second, although our transcriptomic analyses revealed substantial differences in metabolic pathways—particularly those related to cholesterol biosynthesis, direct measurements of lipid metabolites, cholesterol flux, and macrophage lipid accumulation will be required to establish the functional consequences of these transcriptional changes and to determine how IDO activity influences metabolic environments within granulomatous lesions. These experiments are currently in progress in our lab. Third, as shown in **Fig 1c-e**, the IDO1^-/-^ KO only resulted in the abrogation of the IDO1 specific transcripts, and not for IDO2 or TDO. While IDO1 is known to be more important for tryptophan catabolism in lungs, owing to its responsiveness to inflammation(37), it is still possible that the other two enzymes generate sufficient basal activity to prevent the complete abrogation of tryptophan catabolism. This could explain why IDO1-/- KO mice do not exhibit a complete control of *Mtb* replication. Next, while the C3HeB/FeJ mouse model recapitulates several key features of human TB pathology, including necrotizing lung lesions, murine immune responses, and metabolic programs, these features may not fully reflect those in human disease. In particular, necrotic lesions in this mouse strain are driven largely by dysregulated macrophage death and neutrophilic inflammation, lack the organized lymphocytic cuff seen in human or NHP granulomas(38, 39) and may not be completely representative of human TB pathology. Validation of the immunometabolic pathways identified here in faithful experimental models of human TB, e.g., NHPs, will therefore be important to establish the translational relevance of these findings. Finally, our results suggest that IDO influences multiple immunoregulatory pathways, including IL-10 signaling, that may differentially affect host protection during distinct stages of infection. Dissecting how these pathways interact over the course of disease progression will be critical for determining whether therapeutic targeting of IDO could provide sustained benefit during TB treatment. Future work should therefore focus on defining the cellular sources and spatial distribution of IDO activity within granulomas, clarifying the metabolic consequences of IDO-driven **cholesterol and carbon metabolism**, and determining how **pharmacologic inhibition of IDO influences host immunity and bacterial persistence in advanced models of tuberculosis**. Such studies will be essential for evaluating whether modulation of the IDO pathway could potentially serve as a viable strategy for host-directed therapy against TB. An experimental limitation of our work is that it relied on bulk-RNAseq to uncover IDO-cholesterol metabolism interactions in lungs. Bulk-RNAseq cannot resolve cell-type or spatially restricted programs in lungs. These require the use of either single cell RNAseq or spatial transcriptomics, proteomics or metabolomics.

## Methods

### Animals

A mix of male and female C3HeB/FeJ wild-type (WT) and IDO Knock-out (KO) mice at 6-10 weeks of age were purchased from Jackson Laboratory. All the animal experiments in the study were performed in accordance with the Institutional Animal Care and Use Committee (IACUC).

### Bacterial cultures

*Mtb* strain CDC1551 (NR-13649) was obtained from BEI Resources and was grown in 7H9 medium (Middlebrook, Difco) supplemented with 10% oleic acid, albumin, dextrose, with 0.05% Tween 80 and 0.2% glycerol. Cultures were grown till mid-log phase. Aliquots of the cultures were preserved in 25% glycerol and stored at −80 C. These cryopreserved stocks were used for infections.

### Mouse infections

Wild-type and IDO KO C3HeB/FeJ (Jackson’s laboratory) mice were infected with a low dose of *Mtb* strain CDC1551 in a Glas-col aerosol infection chamber. Twenty-four hours after aerosol challenge randomly selected mice were euthanized, and lung homogenates were prepared and plated on 7H11-agar plates containing 10% OADC to quantify the pathogen delivered to lungs. Mice were found to harbor approximately 25-50 CFU of *Mtb* in their lungs. Mice were maintained in Biosafety Level 3 containment thereafter. Randomly selected wild-type and IDO^-/-^KO (n=5, each) mice were euthanized at pre-infection, weeks 4, 8, 12, 16 and 20 post-infection. The experiment was performed two times independently.

### Quantification of *Mtb* burden by CFU counts

Randomly selected wild-type and IDO-KO mice were euthanized at weeks 4, 8, 12, 16 and 20 post-infection. The left lung lobe and 1/3^rd^ of spleen was harvested and homogenized in PBS using a tissue homogenizer (Precellys Touch). The homogenates were serially diluted and plated on 7H11-agar plates containing 10% OADC and incubated at 37 ^0^ C for approximately 30 days. *Mtb* CFUs were counted and the pathogen burdens were estimated.

### Single cell preparation for Flow cytometry

Right superior and middle lung lobes and 2/3^rd^ of spleen were harvested in RPMI 1640 (Gibco) media after euthanasia at weeks 8, 12, 16 and 20 post-infection. Lungs were transferred to a Gentle MACS C Tube containing collagenase type I-A (2 mg/ml, Sigma) and DNase 1 (80 U/ml, Sigma). The tubes were kept in a gentle MACS^TM^ Dissociator (Miltenyi Biotec) for about 35 seconds for proper mixing, followed by incubation at 37 ^0^ C in a shaker for 15 minutes. The tubes were again kept in the Dissociator post-incubation and complete homogenization was done. The spleen was mashed using a 10 ml syringe in RPMI medium containing 10% fetal bovine serum to obtain a single-cell suspension. The lung and spleen tissues were passed through a 100 µm strainer, and RBC lysis (ACK lysis Buffer, Gibco) was performed by incubation at room temperature for 1-2 minutes, followed by washing with RPMI 1640 medium. The cells were counted and used for flow cytometry.

### Flow Cytometry

Single cell suspension of lung and spleen were incubated with fluorochrome-labeled antibodies directed against surface markers for 25 minutes at room temperature, followed by Fixable viability stain 575V (BD Biosciences). Cells were then washed and fixed with Fixation/stabilization buffer (BD Biosciences). Cells were acquired on BD FACS Symphony A3 flow cytometer. Analysis was performed using FlowJo (v10.5.3). Antibody probes included (target, fluorochrome)-CD62L-APC, CD44-AF700, CD4-BV421, CD19-BV605, CD3-BV786, CCR7-PE, CD69-PE-Cy7, CD8-BUV395, CD45-PerCP-Cy5.5, CD11c-APC-Cy7, SiglecF-PE-Cy7, CD206-PE, MHC-II-BUV396, CD11b-BV421, CD123-BUV496, ly6G-AF700.

### Histology

Right lower lung lobe from wild-type and IDO-KO mice at pre-infection and weeks 4, 8, 12, 16 and 20 post-infection were fixed in 10% neutral buffered formalin for one week and transferred to 70% ethanol. Paraffin blocks were then prepared, and 5 µm sections were cut and stained with hematoxylin and eosin.

### Immunohistochemistry

IHC was performed on formalin-fixed, paraffin-embedded lung tissue. Briefly, formalin-fixed lung sections were cut into 5-µm-thick sections. Slides were deparaffinized in xylene and rehydrated with a series of ethanol dilutions and distilled water. Heat-induced antigen retrieval (HIER) was performed using tris buffer followed by citrate buffer (10 mM, pH 6) at 95 to 100 ^°^C for 20 min, followed by blocking in 10% normal goat serum-phosphate-buffered saline with Triton X (PBST). Subsequently, the slides were incubated with anti-IDO antibody (Cat. No. MABF850) for 2 hours followed by subsequent incubation with fluorophore-conjugated secondary antibody for 45 minutes at room temperature. Slides were stained with DAPI (4’,6-diamidino-2-phenylindole) and visualized using a Zeiss LSM 800 and Leica Stellaris 8 confocal microscopes.

### qRT-PCR

Total RNA was extracted from the lungs and spleen of WT and KO mice at pre-infection, weeks 4, 12 and 20 post-infection using Direct-zol RNA Miniprep kit (Zymo Research, catalog R2051). RNA samples were then reverse transcribed to cDNA using iScript Advanced cDNA synthesis kit (Bio-Rad, catalog 1725038). The resulting cDNA was used to quantify the levels of IDO1, IDO2 and TDO genes by using TaqMan Gene expression assays (Applied Biosysytems, Thermo Fisher Scientific) with the following assay IDs: IDO1-Mm00492590_m1, IDO2-Mm00524210_m1, TDO-Mm00451269_m1 and β-actin-Mm02619580_g1. Fold expression of the target genes was analyzed relative to β-actin using ΔΔCt method (or 2^-ΔΔCt^).

### RNA Sequencing

Four biological replicate lung tissues at week 4 and five biological replicates at week 12, from each of the two groups (WT and IDO^-/-^) were used for RNA isolation. Total RNA was isolated using Direct-zol RNA Microprep kit (Zymo Research, catalog R2062). Library preparation was performed using KAPA RNA HyperPrep with RiboErase kit following the manufacturer’s protocol. Agilent 4200 Tapestation was used to assess the quality and size of the libraries, followed by Sequencing on a NovaSeq 6000 instrument and SP flow cell. The data analysis was performed using Partek Flow. Briefly, the raw sequences were subjected to quality control to remove adaptor sequences and low-quality bases. The mouse reference genome C3H_HeJ was used to map reads with STAR (2.7.8a), and read counts were generated using Partek E/M. Exploratory analysis including the PCA and sample to sample distance analysis were performed using R packages DESeq2(40), ggplot2(41) and pheatmap(42). Ingenuity Pathway Analysis (IPA) was used to assess the canonical pathways enriched in wild type mice at different time-points post-infection. To perform a broader analysis a cutoff of p < 0.05 and fold change of up: 1.2 and down: −1.2 was selected.

### Statistical Analysis

Statistical comparisons were performed using two-way analysis of variance (ANOVA) and mixed-effect model in GraphPad Prism (version 10.5.0). A p value of less than 0.05 was considered statistically significant. Data are represented as mean ± SEM.

## Author contributions

AD conducted research, analyzed data and wrote sections of the paper; BS conducted research and analyzed data; VS conducted research and analyzed data; P, BA, CWM, AM and FM-M conducted research; BH-U and SA analyzed data; SAK and DK provided funding and help with data interpretation; SM analyzed data, wrote the paper, and provided funding for the research.

## Acknowledgements

This research was supported by NIH grants AI134245, AI181701 and OD010442.

## Data availability

RNAseq data reported in this manuscript were uploaded to Gene Expression Omnibus (GEO) and can be accessed using the accession number GSE353750.

## References

1. McCaffrey EF, Delmastro AC, Fitzhugh I, Ranek JS, Douglas S, Peters JM, Fullaway CC, Bosse M, Liu CC, Gillen C, Greenwald NF, Anzick S, Martens C, Winfree S, Bai Y, Sowers C, Goldston M, Kong A, Boonrat P, Bigbee CL, Venugopalan R, Maiello P, Klein E, Rodgers MA, Scanga CA, Lin PL, Bendall SC, Kirschner DE, Fortune SM, Bryson BD, Butler JR, Mattila JT, Flynn JL, Angelo M. 2026. The immunometabolic topography of cellular organization and bacterial control in tuberculosis granulomas. Nat Immunol 27:867–880.

2. McCaffrey EF, Donato M, Keren L, Chen Z, Delmastro A, Fitzpatrick MB, Gupta S, Greenwald NF, Baranski A, Graf W, Kumar R, Bosse M, Fullaway CC, Ramdial PK, Forgo E, Jojic V, Van Valen D, Mehra S, Khader SA, Bendall SC, van de Rijn M, Kalman D, Kaushal D, Hunter RL, Banaei N, Steyn AJC, Khatri P, Angelo M. 2022. The immunoregulatory landscape of human tuberculosis granulomas. Nat Immunol 23:318–329.

3. Mehra S, Alvarez X, Didier PJ, Doyle LA, Blanchard JL, Lackner AA, Kaushal D. 2013. Granuloma correlates of protection against tuberculosis and mechanisms of immune modulation by Mycobacterium tuberculosis. J Infect Dis 207:1115–27.

4. Gautam US, Foreman TW, Bucsan AN, Veatch AV, Alvarez X, Adekambi T, Golden NA, Gentry KM, Doyle-Meyers LA, Russell-Lodrigue KE, Didier PJ, Blanchard JL, Kousoulas KG, Lackner AA, Kalman D, Rengarajan J, Khader SA, Kaushal D, Mehra S. 2018. In vivo inhibition of tryptophan catabolism reorganizes the tuberculoma and augments immune-mediated control of Mycobacterium tuberculosis. Proc Natl Acad Sci U S A 115:E62–E71.

5. Collins JM, Siddiqa A, Jones DP, Liu K, Kempker RR, Nizam A, Shah NS, Ismail N, Ouma SG, Tukvadze N, Li S, Day CL, Rengarajan J, Brust JC, Gandhi NR, Ernst JD, Blumberg HM, Ziegler TR. 2020. Tryptophan catabolism reflects disease activity in human tuberculosis. JCI Insight 5.

6. Collins JM, Tukvadze N, Kempker RR. 2025. Targeting Tryptophan Metabolism for Tuberculosis Biomarkers and Host Directed Therapy. J Infect Dis doi:10.1093/infdis/jiaf510.

7. Collins JM, Bobosha K, Narayanan N, Gandhi NR, Day CL, Rengarajan J, Kempker RR, Lau MSY, Nellis M, Tukvadze N, Shah NS, Brust JCM, Nizam A, Ismail NA, Kauffman KD, Sakai S, Jones DP, Barber DL, Ziegler TR, Ernst JD, Blumberg HM, Wassie L, Tuberculosis Research Unit - Role of Antigen-Specific TCRitCoTB. 2025. A Plasma Metabolic Signature to Diagnose Pulmonary Tuberculosis and Monitor Treatment Response. J Infect Dis 232:578–587.

8. Tornheim JA, Paradkar M, Zhao H, Kulkarni V, Pradhan N, Kinikar A, Kagal A, Gupte N, Mave V, Gupta A, Karakousis PC. 2021. The Kynurenine/Tryptophan Ratio Is a Sensitive Biomarker for the Diagnosis of Pediatric Tuberculosis Among Indian Children. Front Immunol 12:774043.

9. Olsson O, Skogmar S, Tesfaye F, Mulleta D, Jansson M, Bjorkman P. 2022. Kynurenine/tryptophan ratio for detection of active tuberculosis in adults with HIV prior to antiretroviral therapy. AIDS 36:1245–1253.

10. McCaffrey EF, Delmastro AC, Singh B, Devi A, Golden NA, Khader SA, Angelo M, Kaushal D, Mehra S. 2025. Therapeutic remodeling of the tuberculosis granuloma with 1-methyl-D-tryptophan enhances CD8(+) T cell-macrophage interactions. bioRxiv doi:10.1101/2025.10.02.680083.

11. Blumenthal A, Nagalingam G, Huch JH, Walker L, Guillemin GJ, Smythe GA, Ehrt S, Britton WJ, Saunders BM. 2012. M. tuberculosis induces potent activation of IDO-1, but this is not essential for the immunological control of infection. PLoS One 7:e37314.

12. McCaffrey EF, Delmastro AC, Fitzhugh I, Ranek JS, Douglas S, Peters JM, Fullaway CC, Bosse M, Liu CC, Gillen C, Greenwald NF, Anzick S, Martens C, Winfree S, Bai Y, Sowers C, Goldston M, Kong A, Boonrat P, Bigbee CL, Venugopalan R, Maiello P, Klein E, Rodgers MA, Scanga CA, Lin PL, Kirschner D, Fortune S, Bryson BD, Butler JR, Mattila JT, Flynn JL, Angelo M. 2025. The immunometabolic topography of tuberculosis granulomas governs cellular organization and bacterial control. bioRxiv doi:10.1101/2025.02.18.638923.

13. Harper J, Skerry C, Davis SL, Tasneen R, Weir M, Kramnik I, Bishai WR, Pomper MG, Nuermberger EL, Jain SK. 2012. Mouse model of necrotic tuberculosis granulomas develops hypoxic lesions. J Infect Dis 205:595–602.

14. Kramnik I, Beamer G. 2016. Mouse models of human TB pathology: roles in the analysis of necrosis and the development of host-directed therapies. Semin Immunopathol 38:221–37.

15. Driver ER, Ryan GJ, Hoff DR, Irwin SM, Basaraba RJ, Kramnik I, Lenaerts AJ. 2012. Evaluation of a mouse model of necrotic granuloma formation using C3HeB/FeJ mice for testing of drugs against Mycobacterium tuberculosis. Antimicrob Agents Chemother 56:3181–95.

16. Gautam US, McGillivray A, Mehra S, Didier PJ, Midkiff CC, Kissee RS, Golden NA, Alvarez X, Niu T, Rengarajan J, Sherman DR, Kaushal D. 2014. DosS is Required for the Complete Virulence of Mycobacterium tuberculosis in Mice with Classical Granulomatous Lesions. Am J Respir Cell Mol Biol doi:10.1165/rcmb.2014-0230OC.

17. Esaulova E, Das S, Singh DK, Choreno-Parra JA, Swain A, Arthur L, Rangel-Moreno J, Ahmed M, Singh B, Gupta A, Fernandez-Lopez LA, de la Luz Garcia-Hernandez M, Bucsan A, Moodley C, Mehra S, Garcia-Latorre E, Zuniga J, Atkinson J, Kaushal D, Artyomov MN, Khader SA. 2021. The immune landscape in tuberculosis reveals populations linked to disease and latency. Cell Host Microbe 29:165–178 e8.

18. Singh DK, Ahmed M, Akter S, Shivanna V, Bucsan AN, Mishra A, Golden NA, Didier PJ, Doyle LA, Hall-Ursone S, Roy CJ, Arora G, Dick EJ, Jr., Jagannath C, Mehra S, Khader SA, Kaushal D. 2025. Prevention of tuberculosis in cynomolgus macaques by an attenuated Mycobacterium tuberculosis vaccine candidate. Nat Commun 16:1957.

19. Munson CW, Kaushal D. 2025. Type I interferons in tuberculosis pathogenesis and prevention. Trends Microbiol doi:10.1016/j.tim.2025.11.003.

20. Munson CW, Kaushal D. 2026. Type I interferons in tuberculosis pathogenesis and prevention. Trends Microbiol 34:293–304.

21. Castro-Portuguez R, Sutphin GL. 2020. Kynurenine pathway, NAD(+) synthesis, and mitochondrial function: Targeting tryptophan metabolism to promote longevity and healthspan. Exp Gerontol 132:110841.

22. Munn DH, Mellor AL. 2004. IDO and tolerance to tumors. Trends Mol Med 10:15–8.

23. Pandey AK, Sassetti CM. 2008. Mycobacterial persistence requires the utilization of host cholesterol. Proc Natl Acad Sci U S A 105:4376–80.

24. Chini A, Guha P, Rishi A, Bhat N, Covarrubias A, Martinez V, Devejian L, Nguyen BN, Mandal SS. 2025. HDLR-SR-BI Expression and Cholesterol Uptake are Regulated via Indoleamine-2,3-dioxygenase 1 in Macrophages under Inflammation. Langmuir 41:11253–11271.

25. Matos R, Fonseca KL, Mereiter S, Maceiras AR, Gomes J, Vilaplana C, Gartner F, Rodrigues PNS, Reis CA, Saraiva M, Magalhaes A. 2021. Mycobacterium tuberculosis Infection Up-Regulates Sialyl Lewis X Expression in the Lung Epithelium. Microorganisms 9.

26. Munn DH, Shafizadeh E, Attwood JT, Bondarev I, Pashine A, Mellor AL. 1999. Inhibition of T cell proliferation by macrophage tryptophan catabolism. J Exp Med 189:1363–72.

27. McCaffrey EF, Delmastro AC, Fitzhugh I, Ranek JS, Douglas S, Peters JM, Fullaway CC, Bosse M, Liu CC, Gillen C, Greenwald NF, Anzick S, Martens C, Winfree S, Bai Y, Sowers C, Goldston M, Kong A, Boonrat P, Bigbee CL, Venugopalan R, Maiello P, Klein E, Rodgers MA, Scanga CA, Lin PL, Bendall SC, Kirschner DE, Fortune SM, Bryson BD, Butler JR, Mattila JT, Flynn JL, Angelo M. 2026. The immunometabolic topography of cellular organization and bacterial control in tuberculosis granulomas. Nat Immunol doi:10.1038/s41590-026-02431-8.

28. Singh B, Singh DK, Ganatra SR, Escobedo RA, Khader S, Schlesinger LS, Kaushal D, Mehra S. 2021. Myeloid-Derived Suppressor Cells Mediate T Cell Dysfunction in Nonhuman Primate TB Granulomas. mBio 12:e0318921.

29. Munn DH. 2012. Blocking IDO activity to enhance anti-tumor immunity. Front Biosci (Elite Ed) 4:734–45.

30. McCaffrey EF, Delmastro AC, Singh B, Devi A, Munson CW, Priyanka, Golden NA, Khader SA, Angelo M, Kaushal D, Mehra S. 2026. Therapeutic remodeling of the tuberculosis granuloma with 1-methyl-D-tryptophan enhances CD8(+) T cell-macrophage interactions. Proc Natl Acad Sci U S A 123:e2528104123.

31. Griffin JE, Pandey AK, Gilmore SA, Mizrahi V, McKinney JD, Bertozzi CR, Sassetti CM. 2012. Cholesterol catabolism by Mycobacterium tuberculosis requires transcriptional and metabolic adaptations. Chem Biol 19:218–27.

32. Lee W, VanderVen BC, Fahey RJ, Russell DG. 2013. Intracellular Mycobacterium tuberculosis exploits host-derived fatty acids to limit metabolic stress. J Biol Chem 288:6788–800.

33. Peyron P, Vaubourgeix J, Poquet Y, Levillain F, Botanch C, Bardou F, Daffe M, Emile JF, Marchou B, Cardona PJ, de Chastellier C, Altare F. 2008. Foamy macrophages from tuberculous patients’ granulomas constitute a nutrient-rich reservoir for M. tuberculosis persistence. PLoS Pathog 4:e1000204.

34. Guerrini V, Prideaux B, Blanc L, Bruiners N, Arrigucci R, Singh S, Ho-Liang HP, Salamon H, Chen PY, Lakehal K, Subbian S, O’Brien P, Via LE, Barry CE, 3rd, Dartois V, Gennaro ML. 2018. Storage lipid studies in tuberculosis reveal that foam cell biogenesis is disease-specific. PLoS Pathog 14:e1007223.

35. Koo MS, Subbian S, Kaplan G. 2012. Strain specific transcriptional response in Mycobacterium tuberculosis infected macrophages. Cell Commun Signal 10:2.

36. Desvignes L, Ernst JD. 2009. Interferon-gamma-responsive nonhematopoietic cells regulate the immune response to Mycobacterium tuberculosis. Immunity 31:974–85.

37. Wang L, Ge S, Zhang Y, Feng D, Zhu T, Zhang L, Zhang C. 2025. The crucial function of IDO1 in pulmonary fibrosis: From the perspective of mitochondrial fusion in lung fibroblasts and targeted molecular inhibition. Acta Pharm Sin B 15:3125–3148.

38. Yan BS, Pichugin AV, Jobe O, Helming L, Eruslanov EB, Gutierrez-Pabello JA, Rojas M, Shebzukhov YV, Kobzik L, Kramnik I. 2007. Progression of pulmonary tuberculosis and efficiency of bacillus Calmette-Guerin vaccination are genetically controlled via a common sst1-mediated mechanism of innate immunity. J Immunol 179:6919–32.

39. Pichugin AV, Yan BS, Sloutsky A, Kobzik L, Kramnik I. 2009. Dominant role of the sst1 locus in pathogenesis of necrotizing lung granulomas during chronic tuberculosis infection and reactivation in genetically resistant hosts. Am J Pathol 174:2190–201.

40. Love M, Anders S, Huber W. 2014. Estimate variance-mean dependence in count data from high-throughput sequencing assays and test for differential expression based on a model using the negative binomial distribution. Genome Biology 15:10–1186.

41. Wickham H. 2016. Data analysis, p 189–201, ggplot2: elegant graphics for data analysis. Springer.

42. Kolde R. 2019. pheatmap: Pretty Heatmaps. R package version 1.0. 12.

